# Coincident clines of multiple chromosomal inversions reveal the co-option of standing genetic variation during colonization of urban habitats in *Littorina* snails

**DOI:** 10.64898/2026.12.18.774232

**Authors:** Alan Le Moan, Alexis Simon, Claire Daguin-Thiébaut, Chloé Robert, Stéphanie Ruault, Rui Faria, Roger Butlin, Kerstin Johannesson, Thomas Broquet

## Abstract

Understanding how species adapt to anthropogenic habitat modifications is a central challenge in evolutionary biology. Such urban adaptation may arise through novel beneficial mutations or through the co-option of standing genetic variation. Here, we investigate these alternative pathways using the marine gastropod *Littorina fabalis*, which comprises two ecotypes adapted to contrasting meter-scale wave-exposure gradients. We compared whole-genome variation across two exposure gradients, one in a natural coastal habitat and the other along an anthropogenic habitat boundary, extending from the sheltered portside to the exposed seaside of a harbour breakwater. We found that genomic differentiation along the harbour gradient closely mirrored that observed across natural populations, with parallel changes in allele frequencies concentrated primarily within 15 previously described chromosomal inversions. These inversions carry pre-existing adaptive variation that appears to have been co-opted along the breakwater, where several inversion arrangements exhibited steep allele-frequency clines, reaching near fixation over just a few metres at the harbour entrance. Beyond inversions, the near-complete replication of ecotype differentiation across natural and harbour gradients, extending across much of the genome, suggests that differentiation also involves the coupling of locally adapted alleles with other components of reproductive isolation. Furthermore, the steeper clines observed along the breakwater and the identification of few candidates harbour-specific loci suggest that harbour habitat may impose additional selective pressures, although these patterns require further validation and replication. Together, our findings demonstrate that pre-existing adaptive variation and associated reproductive barriers can be rapidly co-opted at anthropogenic habitat boundaries supporting establishment of species in non-natural habitats.

## Introduction

The loss of natural habitats caused by increasing urbanisation is one of the main factors responsible for the current decline in biodiversity (Aguilera et al., 2020; Gonçalves-Souza et al., 2020). However, some species thrive in urban environments, sometimes showing adaptations specific to the challenges they present (Perrier et al., 2018; Ravinet et al., 2018; Reid et al., 2016; Santangelo et al., 2022). Understanding the evolutionary origins and the genetic basis of such adaptation to urban life has become a new challenge in the field of evolutionary biology (Miles et al., 2020; Santangelo et al., 2020). At the same time, anthropogenic boundaries between urban and natural habitats provide large-scale natural experiments to investigate evolutionary processes in action (Szulkin et al., 2020).

Interpreting genomic footprints of selection requires careful consideration of the evolutionary processes generating them, as signatures of recent adaptation that are specific to urban pressure must be distinguished from more ancient evolutionary processes. Here, we consider urban-specific adaptation as the selective responses that are specific to urban conditions, such as pollution tolerance or altered behavioural responses to urban disturbances (e.g., noise pollution, artificial light at night). At the genomic level, urban-specific adaptation should produce signatures of recent directional selection, such as extended haplotype homozygosity and/or allele frequency clines along the urbanisation gradient, at loci underlying urban-specific trait variations (N. M. Reid et al., 2016; van’t Hof et al., 2011). However, similar genomic signatures may instead result from a process we term urban co-opting: the process by which variation at pre-existing adaptive loci becomes associated with urban gradients because urbanisation recreates or amplifies the natural environmental gradients that originally shaped their genetic diversity. Distinguishing between urban-specific adaptation and urban co-opting is important for understanding the evolutionary origins and timescales of adaptation to urban environments. Urban-specific adaptation requires selection acting recently on either *de-novo* mutations (like for the melanic form of pepper moth, van’t Hof et al. 2011) or standing variation (as for the toxin resistance of killifish, Reid et al., 2016), leading to new phenotypes adapted to pressures unique to the urban environment. In contrast, urban co-opting occurs when ancient adaptive polymorphisms originally shaped by natural selection sort non-randomly along urban gradients showing some similarity with natural conditions. A related debate has emerged over bill size evolution in great tits (*Parus major*), where the proposed role of supplementary bird feeding in driving recent selection (Bosse et al., 2017) was challenged on the grounds that the observed differences may have evolved over a longer timescale, potentially predating widespread supplementary feeding (Perrier & Charmantier, 2019). While both processes may contribute to adaptation to urban environments, they reflect distinct evolutionary mechanisms occurring over different timeframes.

The spatial correlations between allele frequencies and urbanisation gradients can be very complex when adaptive variation is associated with other reproductive barriers (Bierne et al., 2011). Indeed, locally adapted alleles are often associated with other components of reproductive isolation along natural gradients through a process called coupling (Butlin & Smadja, 2018). Such coupling of barrier loci may initially evolve in allopatry, but can be maintained after secondary contact through the mutual attraction that allele-frequency clines exert on each other (Barton, 1979). Although some components of reproductive isolation may be largely independent of the environment, such as genetic incompatibilities or assortative mating, they can become spatially stabilised at ecotones when coupled to locally adaptive variation (Bierne et al., 2011). As coupling strengthens, barrier alleles may therefore respond indirectly to selection acting on locally adaptive alleles, even when they do not directly contribute to environmental adaptation (Bierne et al., 2011). This process is likely to be particularly relevant to urban co-option, whereby pre-existing adaptive variation is recruited in response to novel urban environments, but less so when urban adaptation arises through *de novo* mutation. The extent to which reproductive barriers established along natural gradients persist in urban environments will depend on how reproductive isolation is genetically structured and how urban habitats are colonised. Relevant factors include time since colonisation, number of founding individuals and whether the contrasting sides of the urban gradient were colonised by differentiated individuals representing distinct locally adapted lineages (Bierne et al., 2011), or by undifferentiated propagules carrying sufficient standing genetic variation for selection to act upon, across the gradient (Schluter & Conte, 2009). Together, these processes and demographic factors can generate strong associations between genetic variation and urbanisation gradients, even when only a fraction of the associated variation may directly contribute to adaptation to urban conditions.

A key consideration is that urban-specific adaptation, urban co-option, and the coupling of reproductive barriers are not mutually exclusive processes. Rather, they may act on different traits and genomic regions, with their combined effects maintaining differentiation over short spatial distances along urbanisation gradients. Although urban-specific adaptation has received considerable attention (Ravinet et al., 2018; Santangelo et al., 2022), the potential role of urban co-option of pre-existing adaptive variation remains comparatively underexplored. One way to overcome this limitation is to focus on classical evolutionary model systems such as ecotype-forming species, in which the history of adaptive divergence and its environmental drivers, as well as other sources of reproductive barriers, are already well characterised. By definition, ecotypes are populations of the same species that are locally adapted to specific ecological settings, such as for instance wave exposure, salinity, or temperature for marine species (Johannesson et al., 2026). Ecotype-forming species therefore harbour substantial standing adaptive variation and often exhibit genetic architectures that facilitate the maintenance and spread of locally adapted alleles, including large structural variants such as chromosomal inversions (Meyer et al., 2024, 2025; Morales et al., 2019). Because inversions often couple multiple forms of reproductive isolation and local adaptation by suppressing recombination among barrier loci (Dopman et al., 2024), they provide a unique opportunity to investigate how pre-existing adaptive variation and barriers to gene flow can shape genomic responses to urbanisation. Ecotype systems relying on inversion polymorphisms therefore offer a powerful framework for disentangling the contribution of historical processes from signatures of urban-specific adaptation.

The marine gastropod *Littorina fabalis* provides an excellent model system for investigating whether adaptation to urban environments arises through de novo mutations or the co-option of pre-existing adaptive variation, and how these processes interact with the coupling of reproductive barriers. This intertidal species naturally forms distinct ecotypes adapted to different conditions found along wave-exposure gradients (Reimchen, 1979; Tatarenkov & Johannesson, 1998). Previous research across two distant geographic areas (Sweden and France) has demonstrated that ecotype divergence involves secondary contact between differentiated lineages, maintained by 15 large chromosomal inversions with parallel clines along meter scale wave-exposure gradients (Le Moan et al., 2024; Pajot et al., 2026). Experimental manipulation in the field, as well as GWAS analyses, show that these inversions are likely carrying alleles for local adaptation to wave-exposure gradients (Kemppainen et al., 2005; Pajot et al., 2026). However, the strong linkage disequilibrium (LD) between the distinct inversions and the significant deficiency in heterozygotes observed at the centre of the ecotype hybrid zone suggest that local adaptation is tightly coupled with other components of reproductive isolation, such as incompatibilities or assortative mating (Le Moan et al., 2024). Importantly, *L. fabalis* has also colonised harbours, the marine equivalent of urban terrestrial habitats (Touchard et al., 2023), where it encounters both anthropogenic environmental gradients that mirror natural wave-exposure variation and novel selective pressures associated with harbour pollution (Aguilera et al., 2020; Gauff et al., 2023). This provides a unique opportunity to investigate how pre-existing adaptive variation, reproductive barriers and novel urban-specific selection jointly shape genomic responses to urban environments. Under urban co-option, we predict that inversion arrangements will change in frequency along the urban wave-exposure gradient, with harbour populations, sheltered by breakwaters, converging towards the arrangement combinations found in naturally sheltered habitats. These genomic changes may also reflect the coupling of reproductive barriers, with the urban transect recapitulating broader ecotype-associated genomic differentiation. At the same time, harbour-specific selective pressures, such as pollution, may contribute additional, urban-specific genomic signatures.

To test these predictions, we analyzed WGS data from *Littorina fabalis* samples collected along a transect crossing a human-built breakwater that extends from inside to outside a harbour constructed in 1980. We compared population structure along this artificial wave-exposure gradient with patterns previously described along a natural wave-exposure gradient located 50 kilometers away (Pajot et al., 2026). This design allowed us to test whether the exposure gradient created by harbour construction replicates the conditions under which *L. fabalis* ecotypes can establish. We then used this evolutionary experiment to get preliminary data to disentangle the signature of *de-novo* adaptation from those expected under urban co-option and/or the coupling of reproductive barriers, providing a framework for future replication across urban environments.

## Method

### Sampling strategy

Urban snails were collected along a ∼350 m transect at the Moulin Blanc marina in Brest, western France (48°38′N, 4°43′W), extending from the sheltered portside to the exposed seaside breakwater across a sharp wave-exposure gradient at its edge (Figure 1). The breakwater was densely colonised by macroalgae, with *Ascophyllum nodosum* predominating on the sheltered portside and *Mastocarpus stellatus* on the exposed seaside. We also sampled another sheltered population ∼300 m outside the harbour, beyond the breakwater, which served as a reference for identifying genetic signatures putatively associated with the harbour environment. Both sampling areas are located on land reclaimed from the sea, representing a relatively recent (< 45 years) urban habitat. In total, 65 *L. fabalis* individuals were collected and georeferenced using a Trimble differential GPS (DGPS). WGS84 coordinates were converted to local X–Y coordinates relative to a reference point (48.38915° N, 4.4333° W) using the *sf* package (Pebesma & Bivand, 2023), and subsequently transformed into least-cost distances along the shoreline following Westram et al. (2018). To assess parallel genetic changes between urban and natural habitats, we compared the Moulin Blanc transect with a previously published transect along a natural wave-exposure gradient at Lampaul-Plouarzel, a nearby site localised 50 km away from Brest (48°46′N, 4°46′W; Figure 1), and where 127 individuals were sampled using a similar procedure (Pajot et al., 2026).

**Figure 1:**
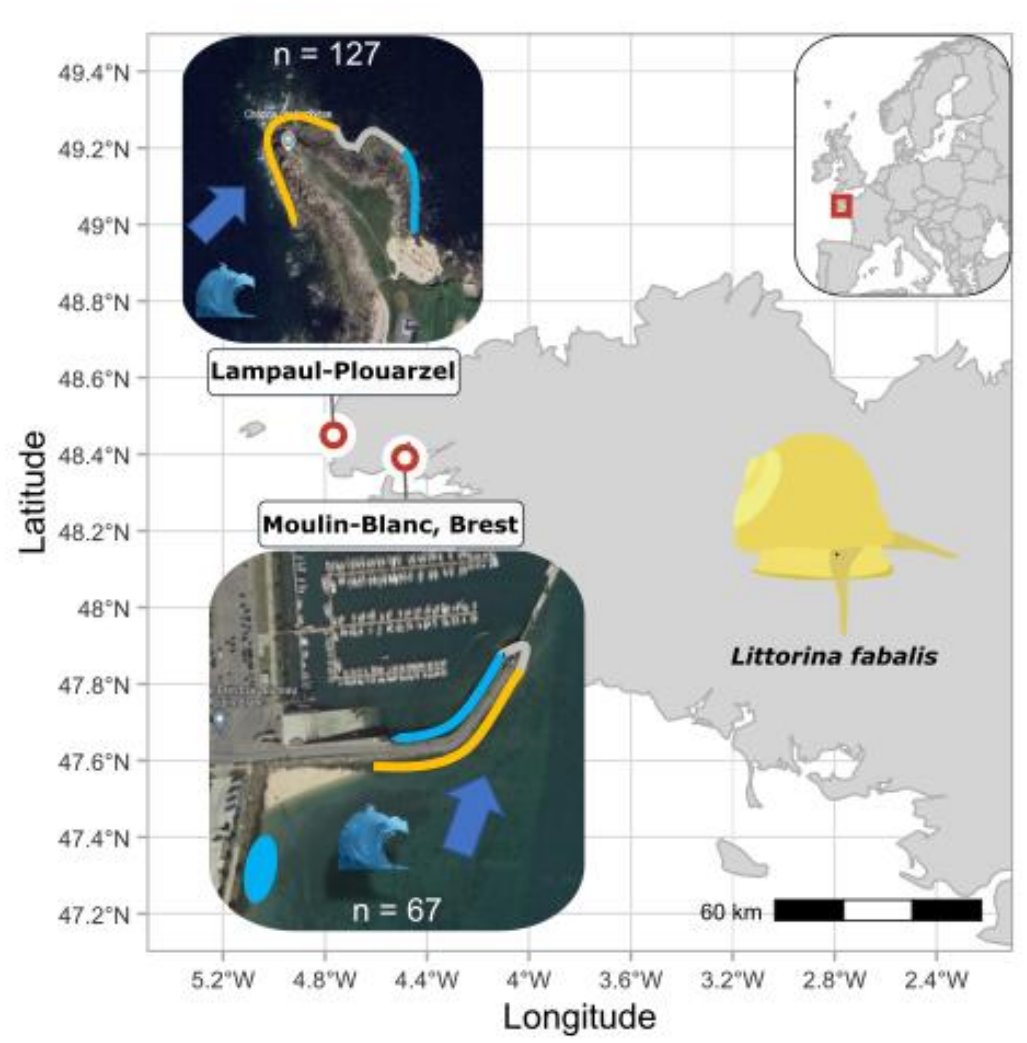
Map of the two sampling sites studied in Brittany (France). The inset in the upper right shows the location of the study area within Europe, while the left insets present satellite images of the natural transect at Lampaul-Plouarzel and the urban transect at Port du Moulin-Blanc (Brest). In each image, the main wave exposure is indicated by a schematic wave representation with an arrow, and the transect across different habitat types is shown by colour coding (orange = exposed population / seaside population of the breakwater; blue = sheltered population / portside population of the breakwater; grey = transition zones). In Brest, the light blue ellipse highlights the sheltered population located outside the harbour.

At Moulin Blanc, individuals collected within the marina were classified as the breakwater portside population (28 snails; transect positions 0–195 m), whereas those collected on the outer side of the breakwater were classified as the breakwater seaside population (20 snails; 220–350 m). Four individuals sampled directly at the breakwater edge were classified as occupying the sharp habitat-transition zone. In contrast, the habitat transition at the natural site in Lampaul-Plouarzel was less discrete; its boundaries were therefore defined based on prior knowledge of the area of ecotype overlap reported by Pajot et al. (2026). Accordingly, individuals from the natural site sampled between 140 and 250 m were classified as part of the transition zone (74 snails), while those sampled before 140 m were assigned to the sheltered population (16 snails) and those beyond 250 m to the exposed population (34 snails). For each individual, a photograph was taken and processed in ImageJ to measure shell size, defined as the linear distance between the aperture lip and the apex. Shell size is considered an adaptive trait and has previously been shown to vary along wave-exposure gradients (Pajot et al., 2026; Tatarenkov & Johannesson, 1998). However, we detected no appreciable variation in shell size across the Moulin Blanc transect (Figure S1) and therefore did not consider this trait further in subsequent analyses. For all individuals from both transects, foot tissue was preserved in ethanol for subsequent DNA extraction.

### WGS library preparation

DNA extraction was performed using either the CTAB protocol described by Panova et al. (2016) for the samples from the natural site or using magnetic beads according to Kucka and Chan’s protocol (2022) for the urban site. Individual Whole Genome Sequencing (WGS) libraries were prepared also using two different library protocols: (1) most samples from Lampaul-Plouarzel were processed using the Nextera library preparation protocol and sequenced on a Illumina NovaSeq XPlus 25B-300 by SciLifeLab (Solna, Sweden), while (2) all samples from Brest were prepared using a nextera two PCR-steps protocol after DNA tagmentation with an in-house expressed tagmentase (Picelli et al., 2014) and sequenced at Novogene Europe (Munich, Germany) on a Novaseq X+. All WGS libraries were paired-end sequenced at 150 bp with a target coverage of 5×.

### Bioinformatic pipeline

All raw WGS data were processed using a common pipeline detailed in (Reeve, Ghane, et al., 2024) and automated in Pajot et al. (2026) through a snakemake pipeline (Mölder et al., 2025). Specifically, raw individual reads were filtered using fastp to remove adapter sequences and low-quality reads (Phred score < 20). Filtered reads were mapped onto the *L. saxatilis* reference genome (De Jode et al., 2024) available under GenBank accession number JBAMIC000000000.1 using bwa-mem (Li & Durbin, 2009). Mapped reads were then sorted and duplicate reads were marked using SAMtools (Danecek et al., 2021), and the resulting marked alignment files were processed using the mpileup function in BCFtools (Danecek et al., 2021) to extract polymorphism data in VCF format (Danecek et al., 2011). Finally, variants were filtered to retain only SNPs with less than 5% missing data, not located within 5 bp of a potential indel, and with less than 55% observed heterozygosity overall to remove potential paralogous SNPs, using BCFtools and VCFtools (Danecek et al., 2011). This resulted in a final dataset of 14,162,047 filtered SNPs, which was further filtered to keep SNPs with a minor allele frequency of at least 5% and pruned for physical linkage disequilibrium (LD) by randomly selecting one SNP per 1 kb window along the genome. This resulted in a final dataset of 192 snails genotyped for 443,718 filtered SNPs.

### Population structure and inversion detection and genotyping

The genetic structure was explored using principal component analysis (PCA) performed with the adegenet R package (Jombart, 2008). We then examined how this structure varied along the wave-exposure gradient by plotting individual PC scores against position along the sampling transect, used here as a proxy for wave exposure. Finally, local PCA were conducted independently for the natural and urban sites with a 500 kb sliding window approach using a custom R script. This local PCA method allowed us to identify genomic regions exhibiting locally stronger than average genomic structure. In many genomic regions, this analysis distinguished three discrete groups of samples, consistent with the presence of the 15 chromosomal inversions previously described by Pajot et al. (2026) in the Lampaul-Plouarzel population. Polymorphisms from within the boundaries of these putative inversions, whose limits were previously characterised in Pajot et al. (2026), were then extracted and analysed using the find.clusters function set for three groups in order to genotype the inversion karyotype of each sample, following the approach described in Pajot et al. (2026).

### Ecotype differentiation and parallelism across sites

We then focused exclusively on individuals sampled from the sheltered (or portside of the breakwater) and exposed (or seaside of the breakwater) habitats, excluding individuals from the urban and natural transition zones, to investigate patterns of genetic differentiation between habitats. We first calculated the average pairwise *F*_ST_ between each population–habitat combination using the Weir and Cockerham estimator implemented in the R package StAMPP (Pembleton et al., 2013). Allele frequency differences between exposed and sheltered habitats were then calculated independently for the natural (Δfreq*_natural_*) and urban (Δfreq*_urban_*) sites for each SNP. To assess parallel allele frequency shifts across the natural and urban wave-exposure gradients, we computed the Π_habitat_ statistic (Colston-Nepali et al., 2026; Pajot et al., 2026), defined as the product of allele frequency differences in the two sites: Π_habitat_ = Δfreq*_natural_*× Δfreq*_urban_*. Positive values of Π_habitat_ indicate concordant allele frequency changes across environments in the natural and the urban sites, whereas negative values indicate that alternative alleles are associated with opposing ends of the wave-exposure gradients in the natural vs urban habitats. We then identified the top 1% of loci with the largest absolute allele frequency differences (Δfreq outliers) in both the natural and urban populations. Finally, we evaluated the fraction of the top 1% Π_habitat_ outlier falling within the regions previously characterised as chromosomal inversions in Pajot et al. (2026).

### Allele frequency clines

To further investigate the signatures of selection associated with the putative inversions, we estimated the arrangement-frequency clines along the natural and urban transect. Clines were fitted based on karyotypes inferred with the find.clust function in adegenet, using the cline-fitting approach developed by Westram et al. (2018), adapted from (Derryberry et al., 2014). Cline functions were fitted by maximum likelihood using the R package bbmle (Bolker, 2007), with model parameters optimized using the L-BFGS-B algorithm. Parallel clinal changes in inversion frequencies across urban and natural transects would indicate that the same inversions generate significant barrier effects along both natural and human-made wave-exposure gradients, as predicted by the urban co-opting hypotheses, as well as its coupling with others barriers. Finally, we used the fitted urban clines to test whether cline centres coincided with the sharp shift in wave exposure occurring at the harbour entrance, and used the width of the cline to evaluate if the strength of the barrier is similar between both transect.

### Exploring the colonisation history of the portside population

During sampling, we found that the exposed seaside of the breakwater in Brest extended into a more wave-sheltered habitat beyond the breakwater (Figure 1). Although this nearby sheltered habitat was not an initial sampling target, it provided an opportunity to investigate whether the sheltered portside and nearby sheltered populations shared a recent common ancestry. To compare patterns of genomic differentiation, we calculated pairwise *F*_ST_ in non-overlapping 100-kb windows for each population comparison. We then calculated Δ*F*_ST_ for each window as *F*_ST_ (portside vs. seaside) − *F*_ST_ (portside vs. nearby sheltered), such that positive values indicate greater genetic similarity between the portside and nearby sheltered populations than between the portside and seaside populations. We analysed Δ*F*_ST_ distributions separately for genomic regions inside and outside inversions (Pajot et al., 2026) and used one-sample *t*-tests to determine whether mean Δ*F*_ST_ differed significantly from zero. Significantly positive Δ*F*_ST_ values in both collinear and rearranged regions would support a recent direct colonisation of the harbour from a nearby sheltered population. In contrast, positive values within inversions but negative values in collinear regions would be consistent with colonisation from the nearby exposed population followed by adaptation involving standing genetic variation associated with inversions.

### Preliminary screening for potential signatures of harbour-specific adaptation

The preceding analyses suggested that the portside and nearby sheltered populations shared a recent common ancestry. We therefore used the nearby sheltered population as a baseline to identify candidate loci potentially associated with harbour-specific adaptation, while minimising the inclusion of loci associated with broader differentiation between sheltered and exposed ecotypes. We first identified SNPs in the top 1% of *F*_ST_ values between the portside and nearby sheltered populations. We then examined allele frequency clines of these loci along the urban and natural transects using the geographic cline models of Westram et al. (2018), as described above. We retained SNPs as potential candidates for urban-specific adaptation if they showed a clinal pattern along the urban transect, with cline centres near the harbour entrance, but no supported clinal variation along the natural transect of Lampaul-Plouarzel. Clinal variation was considered supported when the cline model had a ΔAIC ≥ 4 relative to either a model of stable allele frequencies or a model of linear frequency variation.

## Results

### Population Structure and Habitat Differentiation

We analysed WGS data from 191 snails collected along two transects: a natural site (Lampaul-Plouarzel) and an urban site (Brest), both spanning gradients from sheltered to wave-exposed habitats. The PCA of 443,718 physically unlinked SNPs revealed a clear separation by the transect position, our proxy for the wave-exposure gradient, along the first principal component at both sites, which captured 10.45% of the total variances (Figure 2A-B). The second axis of the PCA was associated with large-scale geographic structure (Brest vs Lampaul-Plouarzel), though the variance explained by this axis was smaller (3.14%) than that associated with the wave-exposure gradients. Consistent with this pattern, pairwise *F*_ST_ values reflected the habitat structure: the *F*_ST_ between sheltered and exposed habitats in the natural site (*F*_ST_= 0.104) and between the seaside and portside sides of the breakwater (*F*_ST_ = 0.105), were similar and more than twice larger than the geographic *F*_ST_ between Brest and Lampaul-Plouarzel (*F*_ST_ = 0.044 using expose/seaside samples only, and 0.042 using sheltered/portside samples only, Table S1). Overall, these results are consistent with the presence of similar ecotypes segregating not only along the natural exposure gradient as previously documented (Pajot et al., 2026), but also along the human-built exposure gradient.

**Figure 2:**
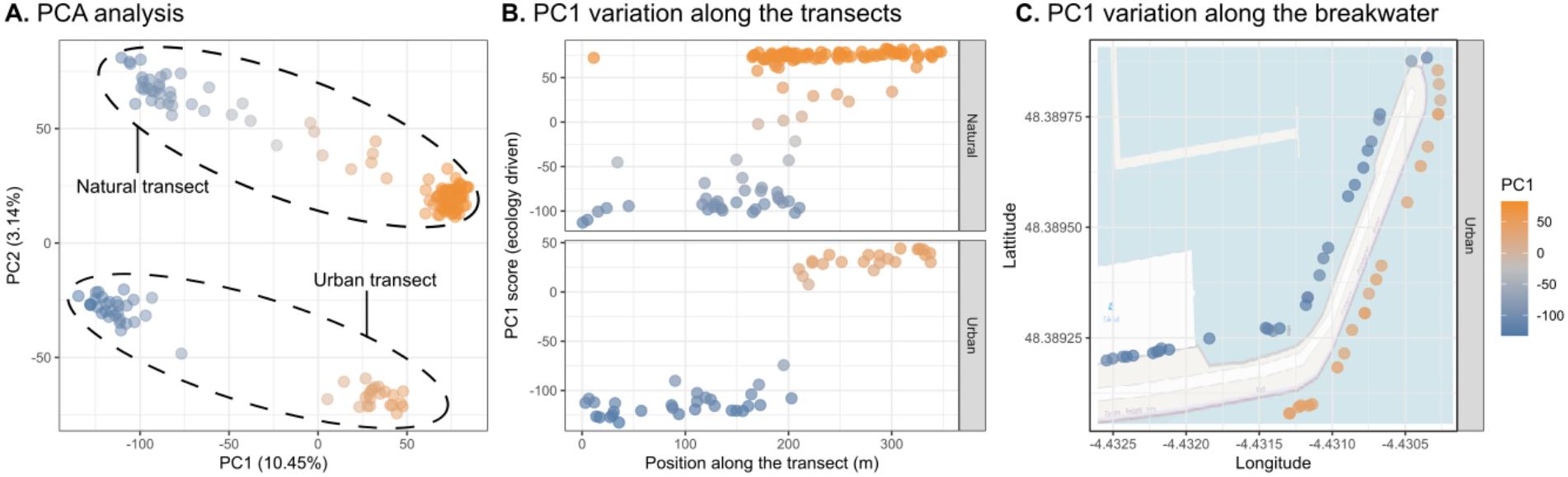
Population structure of *L. fabalis* revealed by principal component analysis. A) Biplot of the first two principal components showing individual snails, with ellipses delineating the natural transect of Lampaul-Plouarzel and the urban transect of Brest. B) PC1 scores for individual snails plotted as a function of their position along each transect (ordered from sheltered/harbour to exposed environment), illustrating the genetic variation associated with habitat differentiation. C) Close-up view of the urban transect location showing individual snails positioned by their geographic coordinates along the breakwater. In all pots, individual snails are coloured by PC1 score.

Although the association with the exposure gradient is broadly similar between the natural and urban sites, the transition zones show notable differences. The transition zone in the natural site can be characterised as bimodal, with a ∼50m wide area where the two genetic backgrounds (i.e., the two ecotypes) overlap (Figure 2B, top panel), and includes a few snails with intermediate PC1 scores whose genomic signatures match those of recent hybrids (Pajot et al., 2026). In contrast, the genetic transition is much more abrupt at the urban site (Figure 2B, bottom panel), and can be characterised as “stepped”, with no clear overlap between the two ecotypes and no intermediate samples (but see below for evidence of gene flow between ecotypes). Interestingly, by examining individual PC1 scores as a function of geographic coordinates (Figure 2C), we see that the genetic transition between the portside and the seaside populations occurs abruptly at the breakwater edge, coinciding with the harbour entrance.

### Chromosomal inversions contribute to most of the parallel frequency changes across natural and urban wave-exposure gradients

Genetic differentiation was highly heterogeneous across the genome, both between sheltered and exposed populations at the natural site and between the seaside and portside populations of the breakwater (Figure 3A–B). The resulting genomic landscapes of SNP differentiation were strongly correlated between the two sites (r²= 0.78, p>0.01). To test formally whether the genetic differences observed over the anthropogenic gradient mirror those observed in nature, we calculated Π_habitat_ statistics comparing allele frequency differences between sheltered and exposed habitats at both sites. The Π_habitat_ statistic, defined as the product of the Δfreq between habitats at natural and urban sites, yields positive value for SNPs showing parallel changes in allele frequency across the two environmental gradients. Shared genetic differentiation was strongly clustered along the chromosomes (Figure 3C), predominantly within genomic regions corresponding to previously identified chromosomal inversions (Le Moan et al., 2024; Pajot et al., 2026). We detected a total of 4,418 top 1% outlier loci in the natural site, 98.88% of which were located within the putative inversions defined in Pajot et al. (2026), and 4,429 in the urban site, 99.04% of which were found within these rearranged regions. Although 71.7% of top 1% outlier loci were shared between sites, 99.5% of the top 1% outliers identified in each site ranked among the top 5% of outliers in the other site. The vast majority of these top 1% outliers (99.9%) showed positive Π_habitat_. Remarkably, we found two outlier loci with negative Π_habitat_ values corresponding to differentiated SNPs at both sites but with alleles associated with opposing habitats. Both these SNPs map to a narrow region on LG14 that is found within a putative inversion (Figure 3C).

**Figure 3.**
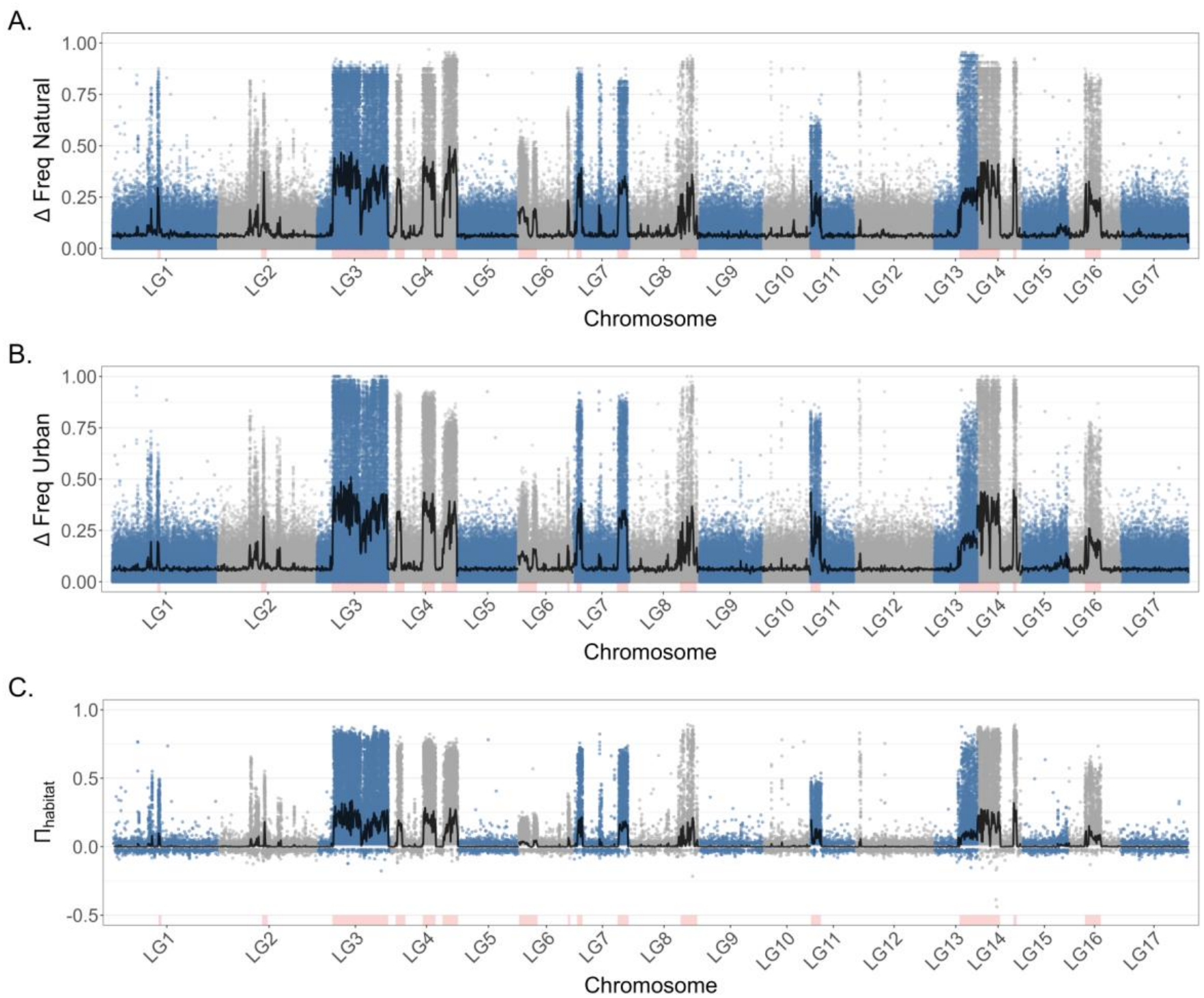
Genome-wide landscape of habitat differentiation. Differences in allele frequencies between sheltered and exposed habitats along the natural transect (A), between the portside and seaside of the breakwater at the urban site (B), and parallel changes in allele frequencies across the natural and urban transects, assessed using the Π_habita_ statistic, that is calculated based on the product of the Δfreq Natural x Δfreq Urban (C). Red boxes at the bottom indicate the positions of the 15 chromosomal inversions previously defined in Pajot et al., 2026.

### The strength of selection differs between natural and urban sites

Inversion-specific multivariate analyses successfully identified all arrangement karyotypes, allowing us to estimate arrangement-frequency clines (Figure S2 & S3). All inversions exhibited clear clinal variation along the environmental gradients, with remarkably concordant cline centres located at approximately 166 m (ranging from 158 to 203 m) in Lampaul-Plouarzel and 203 m (ranging from 182 to 215 m) in Brest (Figure 4). The close coincidence of cline centres at both sites suggests that the inversion clines remain strongly coupled in both populations. In contrast, cline widths differed markedly between sites (Figure 4). Consistent with the genomic patterns revealed by the PCA (Figure 2B), clines were more than four times steeper in the urban environment (mean width = 17 m, Figure 4) than in the natural environment (mean width = 74 m, Figure 4). Heterokaryotypes were more frequent in the natural environment, reflecting the broader overlap between inversion arrangements observed at this site (Figures S2 and S3). However, heterokaryotypes for all inversions were also observed along the urban transect (Figure S3). Notably, individuals carrying both arrangements for the two most differentiated inversions on LG3 and LG14 (one individual for each inversion, and not the same individual) were found right at the edge of the breakwater (Figure S3). This provides evidence of gene flow across the breakwater and suggests that inversion clines are maintained despite ongoing gene flow. The narrow cline widths observed in the urban environment therefore suggest that inversion arrangement frequencies track environmental variation over a much shorter spatial scale than at the natural site, likely reflecting the sharp transition in wave exposure between the two sides of the breakwater.

**Figure 4:**
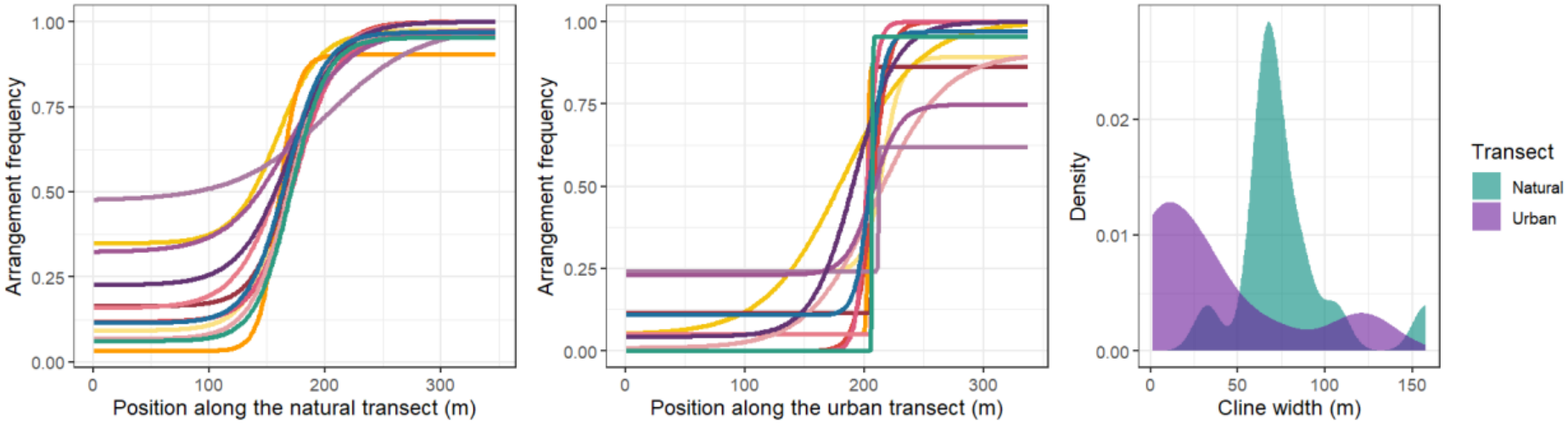
**Arrangement frequency clines** of the 15 inversions in the natural transect (left panel) and urban transect (middle), and distribution of cline width across both transects (right).

### Investigating the origin of the harbour population, and putative signature of harbour-specific adaptation

To investigate the potential origin of the harbour population and identify candidate regions potentially involved in harbour-specific adaptation, we compared the genetic differentiation of portside snails from Brest with that of both the adjacent seaside population and a sheltered population located ∼300 m away along the coastline (Figure 1, blue ellipse). Pairwise *F*_ST_ estimates based on either collinear SNPs or SNPs within inversions consistently showed that portside snails were genetically more similar to the nearby sheltered population 300m away (*F*_ST_ ≈ 0.002 in both type of genomic regions, Table S2 and S3) than to the seaside population only metres away on the opposite side of the breakwater (*F*_ST_ ≈ 0.01 in collinear regions (Table S2) and ≈ 0.38 within inversions (Table S3)). Sliding-window analyses supported this pattern, with higher differentiation between portside and seaside snails than between portside and nearby sheltered snails in 67% of genomic windows overall, 60% of windows in collinear regions and 95% of windows within inversions (Figure 5). The mean difference in *F*_ST_ between these comparisons was significantly greater than zero both in collinear regions (mean Δ*F*_ST_= 0.0023) and inversions (mean Δ*F*_ST_ = 0.0718; both *p* < 0.0001; Figure 5A). Thus, the genetic differentiation across the whole genome is generally more strongly associated with habitat similarity than with geographic proximity, suggesting that portside snails share a more recent common ancestry with sheltered-adapted populations than with the adjacent seaside population.

**Figure 5:**
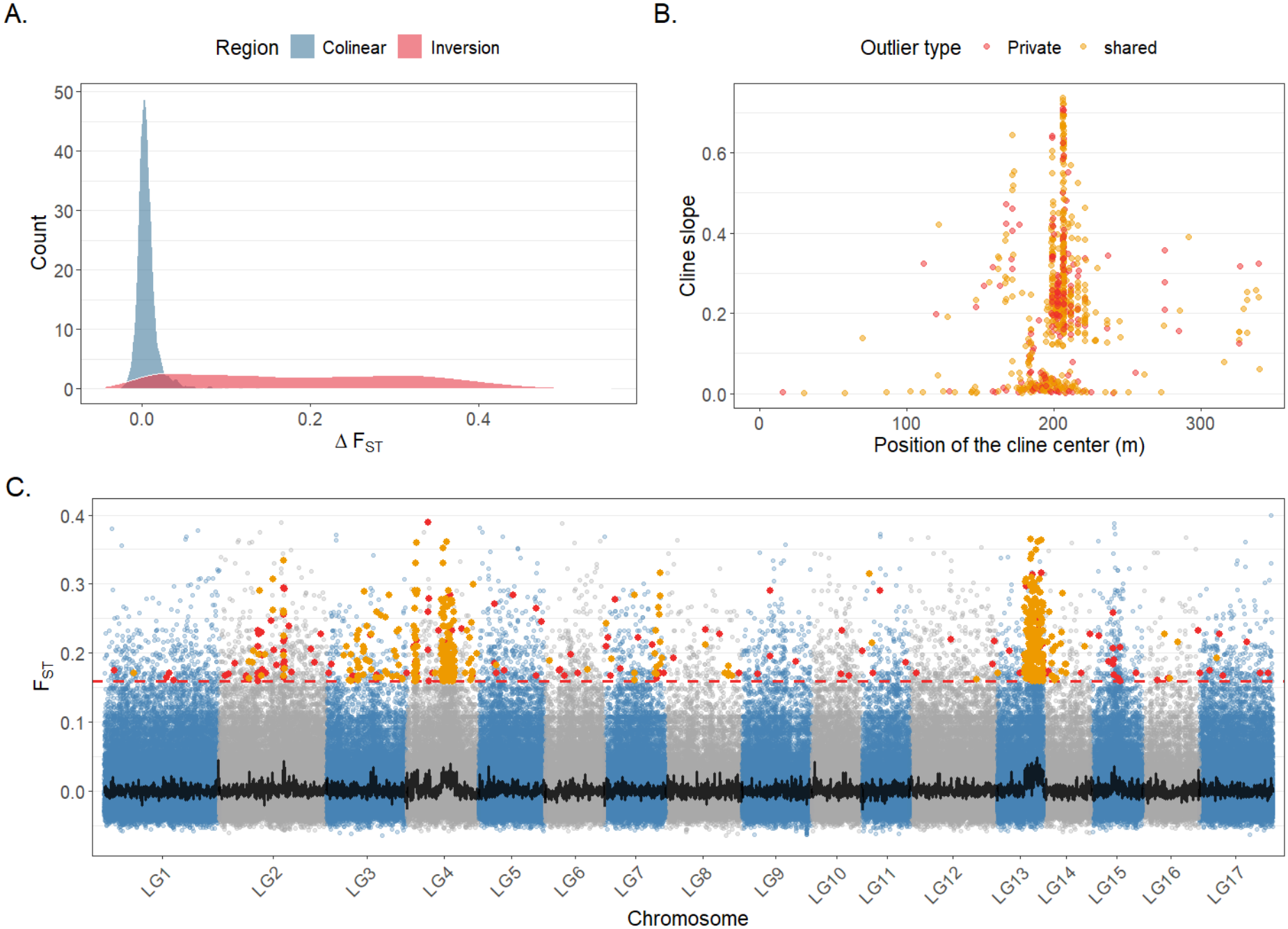
Comparison of the portside population with nearby sheltered and adjacent exposed populations in Brest. **A.** Distribution of Δ*F*_ST_, defined as *F*_ST_ (portside vs. exposed) − *F*_ST_ (portside vs. sheltered). Blue and red indicate collinear and inverted genomic regions, respectively. **B.** Estimated cline slope plotted against cline centre for loci in the top 1% of *F*_ST_ outliers between the portside and nearby sheltered populations. **C.** Manhattan plot of *F*_ST_ between the portside and nearby sheltered populations, with the red line indicating the 99th percentile threshold used to identify the top 1% of outlier loci. In **B.** and **C.** outliers are coloured orange if they show shared clines in the urban and natural transects, and red if detected only in the urban transect.

Genome-wide comparisons between portside and nearby sheltered populations revealed generally low genetic differentiation, with top 1% *F*_ST_ outlier SNPs distributed evenly across the genome (Figure 5C, all dots above the red dashed line), contrasting with the pronounced genomic heterogeneity observed between portside and seaside populations (Figure 3B). Among these loci showing strong differentiation between sheltered sites inside and outside the port, some may be associated with adaptation to the port environment. The best candidates among these would be loci that show clinal variation across the port breakwater but not along the wave-exposure gradient at the natural Lampaul-Plouarzel site. Of the 4,246 outlier loci, only 683 exhibited clinal variation along the urban transect, with cline centres at or near the edge of the breakwater, that is, near the harbour entrance (Figure 5B). Among the 683 loci, 501 also displayed clinal variation along the natural transect (orange SNPs in Figure 5B,C), 95% of which were concentrated within inversions, particularly LG4_Inv2 and LG13_Inv1. Both inversions are nearly fixed in the portside population but remain polymorphic in the nearby sheltered population. By contrast, the remaining 182 loci, which exhibited clinal variation exclusively along the urban transect (red dots in Figure 5 B,C), were more evenly distributed across the genome, with only 35% located within inversions. These results provide a useful starting point for identifying putative urban-specific adaptations, but will require further replication and validation.

## Discussion

Here, we demonstrate that: (1) genetic changes along the breakwater, representing an urban wave-exposure gradient, mirror those observed across natural populations; (2) pre-existing genetic variation within chromosomal inversions accounts for most parallel genetic changes across natural and urban wave-exposure gradients, with sharp allele frequency clines coinciding with the harbour entrance in the urban site; and (3) the near-perfect replication of ecotype differentiation across natural and urban gradients, extending across most of the genome, suggests that differentiation along the breakwater involves not only loci associated with adaptation but also other components of reproductive isolation. The implications of these findings for the processes of urban co-option and the coupling of reproductive barriers are discussed below. Importantly, knowledge of natural populations and their ecological drivers of selection provides a critical baseline for identifying harbour-specific patterns of selection. This allowed us to further show that: (1) the studied breakwater generated steeper allele frequency clines than those typically observed in natural populations, likely reflecting the sharper environmental transitions created by artificial structures; and (2) some SNPs show clear frequency clines at the harbour entrance but not along the natural transect, pointing at potential candidates for harbour-specific adaptation that require further validation. Together, these results advance our understanding of how reproductive barriers become associated with particular ecotones in *Littorina* snails and provide insights into the evolutionary processes shaping urban evolution in marine coastal habitats.

### Rapid establishment of pre-adapted ecotypes along an urban wave-exposure gradient

The speed at which species evolve in response to sudden environmental shifts is a key question in evolutionary biology (Lescak et al., 2015). Experimental evolution studies have addressed this question by creating novel environments and monitoring evolutionary trajectories. For example, river ecotype threespine sticklebacks introduced into an artificial, fish-free pond evolved towards a lake-adapted phenotype within approximately 20 years (Marques et al., 2018). Similarly, sheltered-shore ecotypes of *Littorina saxatilis* introduced onto previously unoccupied, wave-exposed rocky shores evolved towards the exposed-shore ecotype within roughly two decades (Garcia Castillo et al., 2024). Rapid evolutionary shifts have also been documented following natural disturbances, with newly established stickleback populations evolving towards typical lake ecotypes after earthquakes created new lakes in Alaska (Lescak et al., 2015). Harbour systems offer complementary opportunities to investigate how recent anthropogenic habitat modification shapes genetic diversity and evolutionary processes, without the need for controlled experiments or major natural disturbances. Their well-defined ecotones and often well-documented construction histories make them valuable field laboratories for studying these processes (Touchard et al., 2024).

Here, the genetic differentiation between portside and seaside populations separated by only a few metres along an artificial breakwater closely mirrors patterns observed along natural wave-exposure gradients. This suggests that artificial coastal structures, such as harbour breakwaters, can recreate the ecological conditions that promote the formation and maintenance of ecotype transitions in natural coastal environments. Parallel differentiation between *L. fabalis* ecotypes along natural wave-exposure gradients has previously been documented both between nearby sites in Sweden (Le Moan et al., 2024) and across geographically distant sites in France and Sweden (Pajot et al., 2026). Our results extend these findings by showing that comparable ecotype transitions can become established over remarkably short timescales in human-modified environments. Given that the Brest breakwater was built in 1980, the resulting hybrid zone must have formed within a few decades, corresponding to approximately 40 generations, assuming a one-year generation time (Reid, 1996). Importantly, previous work suggests that *L. fabalis* ecotypes diverged during an ancient period of allopatry before coming into secondary contact repeatedly across Europe (Le Moan et al., 2024). Our results suggest that a similar process occurred following harbour construction in Brest. Across most of the genome, the portside population is genetically more similar to the sheltered population located approximately 300 m away than to the exposed population just a few metres away, on the opposite side of the breakwater. This pattern suggests that the two sides were colonised by already differentiated ecotypes, with the sheltered ecotype establishing on the harbour side and the exposed ecotype on the seaward side, rather than both environments being colonised by a single ancestral population that subsequently adapted to contrasting conditions (Welsh et al., 2013), a scenario contrasting with other experiments mentioned above (Marques et al. 2022, Garcia-Castillo et al., 2024)

Remarkably, the shared genetic differentiation observed along natural and artificial wave-exposure gradients is concentrated within the 15 chromosomal inversions previously identified in natural populations (Le Moan et al., 2024; Pajot et al., 2026). Such parallel differentiation across wave-exposure gradients, largely driven by alleles captured within chromosomal inversions, is well documented in *Littorina* snails (Morales et al., 2019; Reeve, Butlin, et al., 2024; Westram et al., 2021). However, our study provides the first evidence that this pattern of parallelism also extends to an anthropogenic exposure gradient. Thus, our results further highlight the important role of chromosomal inversions, not only in maintaining and facilitating the spread of adaptive allele combinations during adaptation to novel environments (Bassham et al., 2018; Garcia Castillo et al., 2024), but also in preserving adaptive differentiation between ecotypes following secondary contact, as appears to be the case in our system. These findings support the urban co-option hypothesis, whereby standing genetic variation maintained within chromosomal inversions becomes associated with urban environmental gradients through the sorting and establishment of pre-existing adaptive alleles. Overall, our study reinforces the view that harbours can act as field laboratories for studying marine evolution in the Anthropocene (Touchard et al., 2020), providing opportunities to investigate how rapid ecological divergence and secondary contact interact with chromosomal rearrangements to shape and maintain adaptive differentiation despite gene flow.

### Reproductive barriers coupled with adaptive variation are trapped at the urban ecotone

Previous work has demonstrated that while local adaptation contributes to differentiation between the two ecotypes (e.g. Kemppainen et al., 2005; Pajot et al., 2026), adaptive divergence alone is unlikely to explain the extent of genetic differentiation between ecotypes and the level of inversion coupling observed across contact zones (Le Moan et al., 2024, Pajot et al., 2026). Instead, reproductive isolation between the *L. fabalis* ecotypes is likely a multifaceted process where intrinsic barriers, such as genetic incompatibilities and assortative mating, also contribute to ecotype reproductive isolation (Le Moan et al., 2024). Consequently, the genetic differentiation observed along the urban transect may not simply reflect the co-option of locally adapted alleles, but rather their coupling with pre-existing reproductive barriers that also contribute to the reproductive isolation along natural wave-exposure gradients (Bierne et al., 2011). Strikingly, the frequency clines of these reproductive barriers stabilised precisely where it would be expected: at the entrance of the harbour, where the breakwater creates an abrupt transition in wave exposure and brings the two ecotypes into contact. Similar sharp transitions at harbour entrances have also been documented in the blue mussel complex (*Mytilus* spp.), where clines in ancient barrier loci coincide with harbour entrance (Simon et al., 2020). Despite major differences in life history between these systems - *Mytilus* species have passive larval dispersal and a sessile adult phase, whereas *Littorina* snails are direct developers with limited adult movement - the recurrence of such patterns indicates that ecotones separating the harbour from the open water can act as powerful traps for pre-existing reproductive barriers.

The clearest difference between natural and urban transects lies in the shape of the transition zone. In the natural habitats studied here (Pajot et al., 2026), as well as in previously described Swedish populations (Le Moan et al., 2024), ecotype transitions take the form of bimodal hybrid zones, with the two ecotypes co-occurring across habitat transitions extending for approximately 50 m. In contrast, the genetic transition along the breakwater is much sharper (a few meters), with a narrower contact zone and lower levels of hybridization. This sharp transition is also observed in the steeper frequency clines observed at most inversions in Brest compared with those reported from natural populations (Le Moan et al., 2024, Pajot et al., 2026). Such a pattern could be explained by the sharper environmental transition imposed by the breakwater, which may generate stronger selection across the urban wave-exposure gradient, resulting in a steeper inversion cline (Barton & Gale, 1993). Indeed, urban habitats are often thought to alter the strength and direction of selective pressures, either by intensifying directional selection or by relaxing constraints present in natural environments (Charmantier et al., 2024; Fugère & Hendry, 2018). However, interpreting the patterns of genetic cline observed along urban wave-exposure gradients requires careful consideration of several potentially confounding factors.

Along environmental gradients extending over a spatial scale slightly larger than the dispersal ability of a species (as is likely the case here, with *L. fabalis* dispersal estimated around eight meters per generation, Le Moan et al., 2024), allele-frequency clines emerge from the interplay among selection, dispersal, and time since secondary contact or hybrid zone formation (Endler, 1977; Slatkin, 1973). Consequently, the steeper clines observed in the urban context could result from any combination of these three processes. First, the sharp wave-exposure discontinuity created by the breakwater may strengthen divergent selection acting on inversion polymorphisms, thereby producing narrower clines. In this respect, harbour breakwaters illustrate how anthropogenic structures can amplify the abruptness of ecological transitions (both in the rate of change, and eventually to the absolute differences in exposure level observed over the breakwater) to levels that are likely uncommon in natural environments. Second, the Brest breakwater is composed of large, angular granite blocks that may reduce snail movement relative to the more continuous habitats typically found along natural shorelines, potentially limiting dispersal and gene flow across the habitat boundary. Third, because the harbour was constructed only recently, the hybrid zone may not yet have reached migration–selection equilibrium, and the observed cline widths could therefore still reflect transient dynamics following secondary contact. Although this hypothesis cannot be excluded, it appears less likely given the age of the harbour. Assuming an average dispersal distance of approximately eight metres per generation (as estimated from natural sites in Le Moan et al., 2024), the ∼40 generations since the harbour was constructed should have allowed substantial overlap between the two ecotypes. Thus, the persistence of clines substantially narrower than expected from dispersal alone suggests that stronger selection, reduced dispersal, or both contribute to maintaining these steep transitions. However, our data cannot distinguish between these explanations. Distinguishing their relative contributions will require experimental validation (e.g. reciprocal transplants), comparisons across multiple urban hybrid zones, and temporal monitoring to determine whether these clines persist or gradually broaden towards migration–selection equilibrium.

### An opportunity for identifying local adaptation to urban habitats?

Although urban co-option and urban-specific adaptation are conceptually distinct processes, they may act in parallel and be interconnected. By maintaining reproductive barriers between ecotypes occupying contrasting habitats, the co-option of locally adapted alleles already coupled with other components of reproductive isolation may reduce gene flow and migration load, potentially facilitating subsequent adaptation to novel urban environments (Lenormand, 2002). In Brest, comparisons between portside and a nearby sheltered population revealed a limited number of outlier loci, some of which exhibited clinal variation along the breakwater but not along natural wave-exposure gradients. These loci represent candidates for harbour-specific adaptation, potentially driven by environmental pressures unique to harbour environments, such as pollution. For instance, tributyltin (TBT), formerly widely used in antifouling paints, is known to induce imposex in marine gastropods, including *Littorina*, thereby impairing female reproduction (Oehlmann et al., 1998). If harbour-specific selection acts on traits or genes involved in such responses, it could potentially reinforce existing barriers to gene flow between *L. fabalis* ecotypes. However, most candidate loci remain polymorphic across both natural and urban sites and exhibit weaker differentiation than the strongest outliers identified along either gradient, and are widely distributed across the genome. Thus, the possibility remains that these urban-specific clines reflect linked neutral variation shaped by the broader selective and demographic history of the ecotypes, rather than direct responses to harbour-specific selection. At this stage, distinguishing between these alternative explanations will require further investigation, and replication across multiple harbours.

## Conclusion

In conclusion, our study shows that the establishment of populations in new urban habitats can be strongly shaped by pre-existing evolutionary processes. Rather than reflecting adaptation from a common ancestral population to contrasting urban environments, the genetic patterns observed in Brest are most consistent with the colonisation of either side of the breakwater by already differentiated, locally adapted ecotypes, followed by secondary contact and the rapid formation of a new hybrid zone at the harbour boundary. The strong parallelism between natural and artificial wave-exposure gradients further indicates that the ecological conditions underlying this differentiation are not specific to urban environments. What distinguishes the harbour system is instead the sharpness of the resulting ecotype transition, potentially reflecting a steeper wave-exposure gradient across the breakwater than typically occurs in natural coastal habitats. This provides a striking example of how historical divergence, pre-existing adaptive variation and coupled components of reproductive isolation can facilitate the establishment and persistence of differentiated lineages at an anthropogenic habitat boundary. At the same time, the steeper allele-frequency clines and harbour-specific candidate loci identified in our study provide a first step towards investigating whether additional selective pressures associated with urbanisation may also contribute to these patterns, a hypothesis that warrants further investigation and replication. More broadly, our findings highlight the importance of accounting for historical and contemporary evolutionary processes, and their interactions, when investigating adaptation to urban environments.

## Supporting information

Supplementary materiel

## Data availability statement

Raw sequencing fastq files of samples from the natural population located in Lampaul-Plouarzel and Brest are available from NCBI using the accession number <u>PRJNA1474442</u> **and TBC respectively.** The final filtered vcf file containing 191 individuals genotyped at 440.000 SNPs analysed in the manuscript, and the associated R script, is available as Zenodo archive.

## Acknowledgement

We are sincerely grateful to Paul Mulot and Romain Berry for their invaluable help during what proved to be a particularly challenging day of field sampling. We thank Laurent Leveque for his assistance in setting up the DGPS, and Basile Pajot for his help with the Snakemake pipeline. We are grateful to Anne-Sophie Le Port and Sabine Joncour for their help in Tn5 surexpression. We are also grateful to Nicolas Bierne and Frédérique Viard for insightful discussions on the potential of harbours as natural laboratories for studying evolution. We further thank the DISEEM team at the Station Biologique de Roscoff and the broader *Littorina* research community for the many stimulating discussions that helped shape and frame this work. This work benefited from access to the EMBRC-France (ANR-10-INSB-0002) Roscoff genomics platform Genomer, and to the Roscoff Bioinformatics platform ABiMS, part of the Institut Français de Bioinformatique (ANR-11-INBS-0013), both part of the Biogenouest network. We also acknowledge the financial support of PACOBAR BIENVENÜE; EVOLCOAST EC2CO from INSU-CNRS, and Biosciences from Kungliga Vetenskapsakademien (BS2023-0035).

## References

Aguilera, M. A., Tapia, J., Gallardo, C., Núñez, P., & Varas-Belemmi, K. (2020). Loss of coastal ecosystem spatial connectivity and services by urbanization : Natural-to-urban integration for bay management. Journal of Environmental Management, 276, 111297. 10.1016/j.jenvman.2020.111297

Barton, N. H. (1979). The dynamics of hybrid zones. Heredity, 43(3), 341-359. 10.1038/hdy.1979.87

Barton, N. H., & Gale, K. S. (1993). Genetic Analysis of Hybrid Zones. 10.1093/oso/9780195069174.003.0002

Bassham, S., Catchen, J., Lescak, E., von Hippel, F. A., & Cresko, W. A. (2018). Repeated Selection of Alternatively Adapted Haplotypes Creates Sweeping Genomic Remodeling in Stickleback. Genetics, 209(3), 921-939. 10.1534/genetics.117.300610

Bierne, N., Welch, J., Loire, E., Bonhomme, F., & David, P. (2011). The coupling hypothesis : Why genome scans may fail to map local adaptation genes. Molecular Ecology, 20(10), 2044-2072. 10.1111/j.1365-294X.2011.05080.x

Bolker, B. & R Development Core Team. (2007). bbmle : Tools for General Maximum Likelihood Estimation (p. 1.0.26) [Jeu de données]. 10.32614/CRAN.package.bbmle

Bosse, M., Spurgin, L. G., Laine, V. N., Cole, E. F., Firth, J. A., Gienapp, P., Gosler, A. G., McMahon, K., Poissant, J., Verhagen, I., Groenen, M. A. M., van Oers, K., Sheldon, B. C., Visser, M. E., & Slate, J. (2017). Recent natural selection causes adaptive evolution of an avian polygenic trait. Science, 358(6361), 365-368. 10.1126/science.aal3298

Butlin, R. K., & Smadja, C. M. (2018). Coupling, Reinforcement, and Speciation. The American Naturalist, 191(2), 155-172. 10.1086/695136

Charmantier, A., Burkhard, T., Gervais, L., Perrier, C., Schulte-Hostedde, A. I., & Thompson, M. J. (2024). How does urbanization affect natural selection? Functional Ecology, 38(12), 2522-2536. 10.1111/1365-2435.14667

Colston-Nepali, L., Doniol-Valcroze, P., Penaud, B., Reisser, C., Cornette, F., Roux, C., Fraïsse, C., Lapègue, S., & Bierne, N. (2026). Parallel differentiation extends beyond chromosomal inversions to small genomic islands on a background of rampant gene flow in the European flat oyster (Ostrea edulis) (p. 2026.09.28.755087). bioRxiv. 10.64898/2026.09.28.755087

Danecek, P., Auton, A., Abecasis, G., Albers, C. A., Banks, E., DePristo, M. A., Handsaker, R. E., Lunter, G., Marth, G. T., Sherry, S. T., McVean, G., Durbin, R., & Group, 1000 Genomes Project Analysis. (2011). The variant call format and VCFtools. Bioinformatics, 27(15), 2156-2158. 10.1093/bioinformatics/btr330

Danecek, P., Bonfield, J. K., Liddle, J., Marshall, J., Ohan, V., Pollard, M. O., Whitwham, A., Keane, T., McCarthy, S. A., Davies, R. M., & Li, H. (2021). Twelve years of SAMtools and BCFtools. GigaScience, 10(2). 10.1093/gigascience/giab008

De Jode, A., Faria, R., Formenti, G., Sims, Y., Smith, T. P., Tracey, A., Wood, J. M. D., Zagrodzka, Z. B., Johannesson, K., Butlin, R. K., & Leder, E. H. (2024). Chromosome-scale Genome Assembly of the Rough Periwinkle Littorina saxatilis. Genome Biology and Evolution, 16(4). 10.1093/gbe/evae076

Derryberry, E. P., Derryberry, G. E., Maley, J. M., & Brumfield, R. T. (2014). hzar : Hybrid zone analysis using an R software package. Molecular Ecology Resources, 14(3), 652-663. 10.1111/1755-0998.12209

Dopman, E. B., Shaw, K. L., Servedio, M. R., Butlin, R. K., & Smadja, C. M. (2024). Coupling of Barriers to Gene Exchange : Causes and Consequences. Cold Spring Harbor Perspectives in Biology, 16(8), a041432. 10.1101/cshperspect.a041432

Endler, J. (1977). Geographic Variation, Speciation and Clines. Monographs in population biology, 10, 1-246. 10.2307/2259234

Fugère, V., & Hendry, A. P. (2018). Human influences on the strength of phenotypic selection. Proceedings of the National Academy of Sciences, 115(40), 10070-10075. 10.1073/pnas.1806013115

Garcia Castillo, D., Barton, N., Faria, R., Larsson, J., Stankowski, S., Butlin, R., Johannesson, K., & Westram, A. M. (2024). Predicting rapid adaptation in time from adaptation in space : A 30-year field experiment in marine snails. Science Advances, 10(41), eadp2102. 10.1126/sciadv.adp2102

Gauff, R., Davoult, D., Bohner, O., Coudret, J., Jacquet, S., Loisel, S., Rondeau, S., Wafo, E., & Lejeusne, C. (2023). Unexpected biotic homogenization masks the effect of a pollution gradient on local variability of community structure in a marine urban environment. Journal of Experimental Marine Biology and Ecology, 562, 151882. 10.1016/j.jembe.2023.151882

Gonçalves-Souza, D., Verburg, P. H., & Dobrovolski, R. (2020). Habitat loss, extinction predictability and conservation efforts in the terrestrial ecoregions. Biological Conservation, 246, 108579. 10.1016/j.biocon.2020.108579

Johannesson, K., Malmqvist, G., Leder, E., & Stankowski, S. (2026). Genomic insights into the origin of ecotypes. Trends in Ecology & Evolution, 41(3), 245-260. 10.1016/j.tree.2025.11.011

Jombart, T. (2008). adegenet : A R package for the multivariate analysis of genetic markers. Bioinformatics, 24(11), 1403-1405. 10.1093/bioinformatics/btn129

Kemppainen, P., van Nes, S., Ceder, C., & Johannesson, K. (2005). Refuge function of marine algae complicates selection in an intertidal snail. Oecologia, 143(3), 402-411. 10.1007/s00442-004-1819-5

Kučka, M., & Chan, Y. F. (2022). HMW DNA extraction using magnetic beads v1. 10.17504/protocols.io.b46bqzan

Le Moan, A., Stankowski, S., Rafajlović, M., Ortega-Martinez, O., Faria, R., Butlin, R. K., & Johannesson, K. (2024). Coupling of twelve putative chromosomal inversions maintains a strong barrier to gene flow between snail ecotypes. Evolution Letters, 8(4), 575-586. 10.1093/evlett/qrae014

Lenormand, T. (2002). Gene flow and the limits to natural selection. Trends in Ecology & Evolution, 17(4), 183-189. 10.1016/S0169-5347(02)02497-7

Lescak, E. A., Bassham, S. L., Catchen, J., Gelmond, O., Sherbick, M. L., von Hippel, F. A., & Cresko, W. A. (2015). Evolution of stickleback in 50 years on earthquake-uplifted islands. Proceedings of the National Academy of Sciences, 112(52), E7204-E7212. 10.1073/pnas.1512020112

Li, H., & Durbin, R. (2009). Fast and accurate short read alignment with Burrows–Wheeler transform. Bioinformatics, 25(14), 1754-1760. 10.1093/bioinformatics/btp324

Li, Y., Thomas, G. W. C., Richards, S., Waterhouse, R. M., Zhou, X., & Pfrender, M. E. (2024). Rapid evolution of mitochondrion-related genes in haplodiploid arthropods. BMC Biology, 22(1), 229. 10.1186/s12915-024-02027-4

Marques, D. A., Jones, F. C., Di Palma, F., Kingsley, D. M., & Reimchen, T. E. (2018). Experimental evidence for rapid genomic adaptation to a new niche in an adaptive radiation. Nature Ecology & Evolution, 2(7), 1128-1138. 10.1038/s41559-018-0581-8

Meyer, L., Barry, P., Le Moan, A., Arbiol, C., Castilho, R., Van der Lingen, C., Chlaïda, M., McKeown, N., Ernande, B., Bonhomme, F., Gagnaire, P.-A., & Guinand, B. (2025). Genome divergence between European anchovy ecotypes fuelled by structural variants originating from trans-equatorial admixture. Proceedings of the Royal Society B: Biological Sciences, 292(2058). 10.1098/rspb.2025.1416

Meyer, L., Barry, P., Riquet, F., Foote, A., Sarkissian, C., Cunha, R., Arbiol, C., Cerqueira, F., Desmarais, E., Bordes, A., Bierne, N., Guinand, B., & Gagnaire, P. (2024). Divergence and gene flow history at two large chromosomal inversions underlying ecotype differentiation in the long-snouted seahorse. Molecular Ecology, 33, e17277. 10.1111/mec.17277

Miles, L. S., Carlen, E. J., Winchell, K. M., & Johnson, M. T. J. (2020). Urban evolution comes into its own : Emerging themes and future directions of a burgeoning field. Evolutionary Applications, 14(1), 3-11. 10.1111/eva.13165

Mölder, F., Jablonski, K. P., Letcher, B., Hall, M. B., Dyken, P. C. van, Tomkins-Tinch, C. H., Sochat, V., Forster, J., Vieira, F. G., Meesters, C., Lee, S., Twardziok, S. O., Kanitz, A., VanCampen, J., Malladi, V., Wilm, A., Holtgrewe, M., Rahmann, S., Nahnsen, S., & Köster, J. (2025). Sustainable data analysis with Snakemake. F1000Research. 10.12688/f1000research.29032.3

Morales, H. E., Faria, R., Johannesson, K., Larsson, T., Panova, M., Westram, A. M., & Butlin, R. K. (2019). Genomic architecture of parallel ecological divergence : Beyond a single environmental contrast. Science Advances, 5(12), eaav9963. 10.1126/sciadv.aav9963

Oehlmann, J., Bauer, B., Minchin, D., Schulte-Oehlmann, U., Fioroni, P., & Markert, B. (1998). Imposex in Nucella lapillus and intersex in Littorina littorea : Interspecific comparison of two TBT-induced effects and their geographical uniformity. Hydrobiologia, 378(1), 199-213. 10.1023/A:1003218411850

Pajot, B., Broquet, T., Choo, L. Q., Barry, P., Faria, R., Butlin, R., Johannesson, K., & Le Moan, A. (2026). Inversions support both parallel and location-specific adaptations in snail ecotypes. Journal of Evolutionary Biology, voag060. 10.1093/jeb/voag060

Panova, M., Aronsson, H., Cameron, R. A., Dahl, P., Godhe, A., Lind, U., Ortega-Martinez, O., Pereyra, R., Tesson, S. V. M., Wrange, A.-L., Blomberg, A., & Johannesson, K. (2016). DNA Extraction Protocols for Whole-Genome Sequencing in Marine Organisms. Methods in Molecular Biology, 1452, 13-44. 10.1007/978-1-4939-3774-5_2

Pebesma, E., & Bivand, R. (2023). Spatial Data Science : With Applications in R. Chapman and Hall/CRC. 10.1201/9780429459016

Pembleton, L. W., Cogan, N. O. I., & Forster, J. W. (2013). StAMPP : An R package for calculation of genetic differentiation and structure of mixed-ploidy level populations. Molecular Ecology Resources, 13(5), 946-952. 10.1111/1755-0998.12129

Perrier, C., & Charmantier, A. (2019). On the importance of time scales when studying adaptive evolution. Evolution Letters, 3(3), 240-247. 10.1002/evl3.86

Perrier, C., Lozano del Campo, A., Szulkin, M., Demeyrier, V., Gregoire, A., & Charmantier, A. (2018). Great tits and the city : Distribution of genomic diversity and gene–environment associations along an urbanization gradient. Evolutionary Applications, 11(5), 593-613. 10.1111/eva.12580

Picelli, S., Björklund, Å. K., Reinius, B., Sagasser, S., Winberg, G., & Sandberg, R. (2014). Tn5 transposase and tagmentation procedures for massively scaled sequencing projects. Genome Research, 24(12), 2033-2040. 10.1101/gr.177881.114

Ravinet, M., Elgvin, T. O., Trier, C., Aliabadian, M., Gavrilov, A., & Sætre, G.-P. (2018). Signatures of human-commensalism in the house sparrow genome. Proceedings of the Royal Society B: Biological Sciences, 285(1884). 10.1098/rspb.2018.1246

Reeve, J., Butlin, R. K., Koch, E. L., Stankowski, S., & Faria, R. (2024). Chromosomal inversion polymorphisms are widespread across the species ranges of rough periwinkles (Littorina saxatilis and L. arcana). Molecular Ecology, 33(24), e17160. 10.1111/mec.17160

Reeve, J., Ghane, A., Barry, P., Puente, A. B. la, Butlin, R. K., Choo, L. Q., Moan, A. L., Castillo, D. G., Tamayo, A.-M. P., Kingston, S., Leder, E., Stankowski, S., & Pajot, B. (2024). A standard pipeline for processing short-read sequencing data from Littorina snails V.3. https://www.protocols.io/view/a-standard-pipeline-for-processing-short-read-sequ-dm6gp3m21vzp/v3

Reid, D. G. (1996). Systematics and evolution of Littorina (Vol. 164). London: The Ray Society.

Reid, N. M., Proestou, D. A., Clark, B. W., Warren, W. C., Colbourne, J. K., Shaw, J. R., Karchner, S. I., Hahn, M. E., Nacci, D., Oleksiak, M. F., Crawford, D. L., & Whitehead, A. (2016). The genomic landscape of rapid repeated evolutionary adaptation to toxic pollution in wild fish. Science, 354(6317), 1305-1308. 10.1126/science.aah4993

Reimchen, T. E. (1979). Substratum heterogeneity, crypsis, and colour polymorphism in an intertidal snail (Littorina mariue). 57(5), 1070-1085.

Santangelo, J. S., Miles, L. S., Breitbart, S. T., Murray-Stoker, D., Rivkin, L. R., Johnson, M. T. J., & Ness, R. W. (2020). Urban Environments as a Framework to Study Parallel Evolution. 10.1093/oso/9780198836841.003.0003

Santangelo, J. S., Ness, R. W., Cohan, B., Fitzpatrick, C. R., Innes, S. G., Koch, S., Miles, L. S., Munim, S., Peres-Neto, P. R., Prashad, C., Tong, A. T., Aguirre, W. E., Akinwole, P. O., Alberti, M., Álvarez, J., Anderson, J. T., Anderson, J. J., Ando, Y., Andrew, N. R., … Johnson, M. T. J. (2022). Global urban environmental change drives adaptation in white clover. Science, 375(6586), 1275-1281. 10.1126/science.abk0989

Schluter, D., & Conte, G. L. (2009). Genetics and ecological speciation. Proceedings of the National Academy of Sciences of the United States of America, 106 Suppl 1(Suppl 1), 9955-9962. 10.1073/pnas.0901264106

Simon, A., Arbiol, C., Nielsen, E. E., Couteau, J., Sussarellu, R., Burgeot, T., Bernard, I., Coolen, J. W. P., Lamy, J.-B., Robert, S., Skazina, M., Strelkov, P., Queiroga, H., Cancio, I., Welch, J. J., Viard, F., & Bierne, N. (2020). Replicated anthropogenic hybridisations reveal parallel patterns of admixture in marine mussels. Evolutionary Applications, 13(3), 575-599. 10.1111/eva.12879

Slatkin, M. (1973). Gene flow and selection in a cline. Genetics, 75(4), 733-756. 10.1093/genetics/75.4.733

Szulkin, M., Munshi-South, J., & Charmantier, A. (2020). Urban Evolutionary Biology. Oxford University Press.

Tatarenkov, A., & Johannesson, K. (1998). Evidence of a reproductive barrier between two forms of the marine periwinkleLittorina fabalis(Gastropoda). Biological Journal of the Linnean Society, 63(3), 349-365. 10.1006/bijl.1997.0184

Touchard, F., Simon, A., Bierne, N., & Viard, F. (2023). Urban rendezvous along the seashore : Ports as Darwinian field labs for studying marine evolution in the Anthropocene. Evolutionary Applications, 16(2), 560-579. 10.1111/eva.13443

van’t Hof, A. E., Edmonds, N., Dalíková, M., Marec, F., & Saccheri, I. J. (2011). Industrial Melanism in British Peppered Moths Has a Singular and Recent Mutational Origin. Science, 332(6032), 958-960. 10.1126/science.1203043

Westram, A. M., Faria, R., Johannesson, K., & Butlin, R. (2021). Using replicate hybrid zones to understand the genomic basis of adaptive divergence. Molecular Ecology, 30(15), 3797-3814. 10.1111/mec.15861

Westram, A. M., Rafajlović, M., Chaube, P., Faria, R., Larsson, T., Panova, M., Ravinet, M., Blomberg, A., Mehlig, B., Johannesson, K., & Butlin, R. (2018). Clines on the seashore : The genomic architecture underlying rapid divergence in the face of gene flow. Evolution Letters, 2(4), 297-309. 10.1002/evl3.74

