## Supplementary materiel for "Coincident clines of multiple chromosomal inversions reveal the co-option of standing genetic variation during colonization of urban habitats in *Littorina* snails"

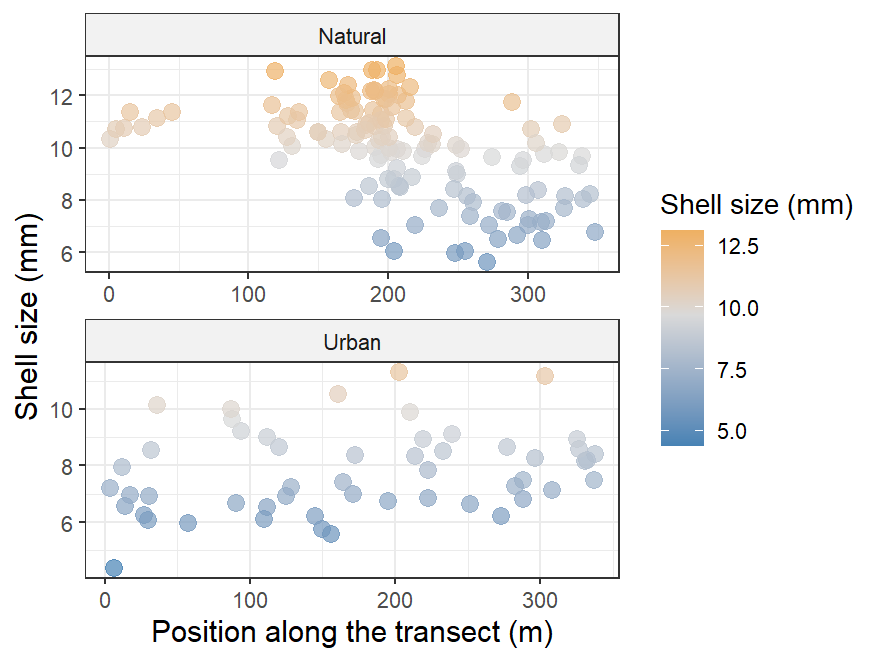
**Figure S1: Shell size variation along the natural (top) and urban (bottom) transects.** Along the natural transect, shell size decreases from the sheltered section (toward 0) towards the exposed section (toward the end of the transect), with a marked size change around 200 m, consistent with the pattern previously described by Pajot et al. In contrast, no clear variation in shell size is observed along the urban transect, despite the sharp exposure transition at the harbour entrance, located between 195 and 220 m.

**Table S1:** Pairwise genetic differentiation (*F_ST_*) on the overall dataset.

| **Population** | **Natural_Exposed** | **Natural_Sheltered** | **Urban_Seaside** | **Urban_Portside** |
| --- | --- | --- | --- | --- |
| **Natural_Sheltered** | 0.104 |  |  |  |
| **Urban_Seaside** | 0.040 | 0.118 |  |  |
| **Urban_Portside** | 0.148 | 0.044 | 0.105 |  |
| **Urban_Sheltered** | 0.142 | 0.042 | 0.100 | 0.002 |

**Table S2:** Pairwise genetic differentiation (*F_ST_*) after excluding SNPs located within chromosomal inversions.

| **Population** | **Natural_Exposed** | **Natural_Sheltered** | **Urban_Seaside** | **Urban_Portside** |
| --- | --- | --- | --- | --- |
| **Natural_Exposed** |  |  |  |  |
| **Natural_Sheltered** | 0.0093 |  |  |  |
| **Urban_Seaside** | 0.0384 | 0.0430 |  |  |
| **Urban_Portside** | 0.0503 | **0.0430** | **0.0101** |  |
| **Urban_Sheltered** | 0.0488 | 0.0414 | 0.0096 | **0.0019** |

**Table S3:** Pairwise genetic differentiation (*F_ST_*) calculated using SNPs located within chromosomal inversions only.

| **Population** | **Natural_Exposed** | **Natural_Sheltered** | **Urban_Seaside** | **Urban_Portside** |
| --- | --- | --- | --- | --- |
| **Natural_Exposed** |  |  |  |  |
| **Natural_Sheltered** | 0.3906 |  |  |  |
| **Urban_Seaside** | 0.0491 | 0.3506 |  |  |
| **Urban_Portside** | 0.4360 | 0.0477 | 0.3874 |  |
| **Urban_Sheltered** | 0.4237 | 0.0440 | 0.3710 | 0.0032 |

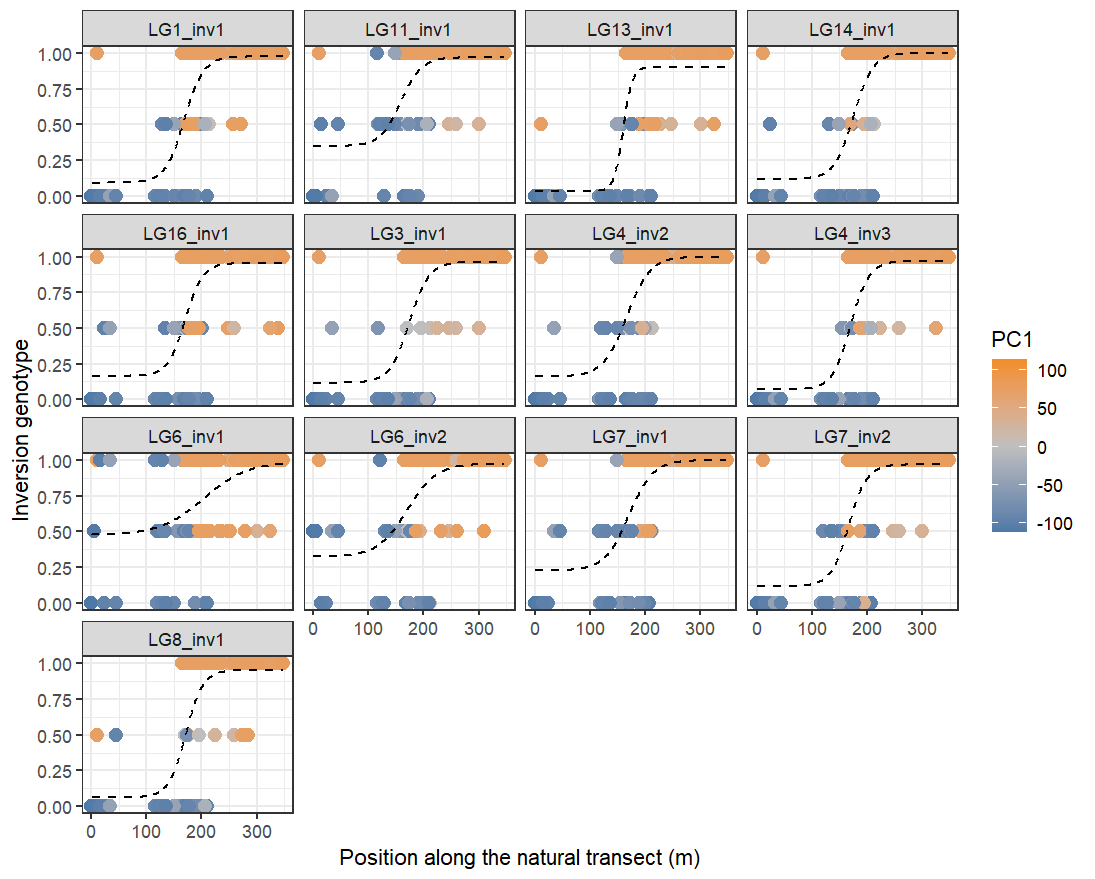

**Figure S2: Arrangement frequency cline** for the natural transect. Dotted line represents the results of the best fitted cline with bbmle, and dots are individual snail genotypes inferred from local DAPC, and coloured by the PC1 score as in Figure 1.

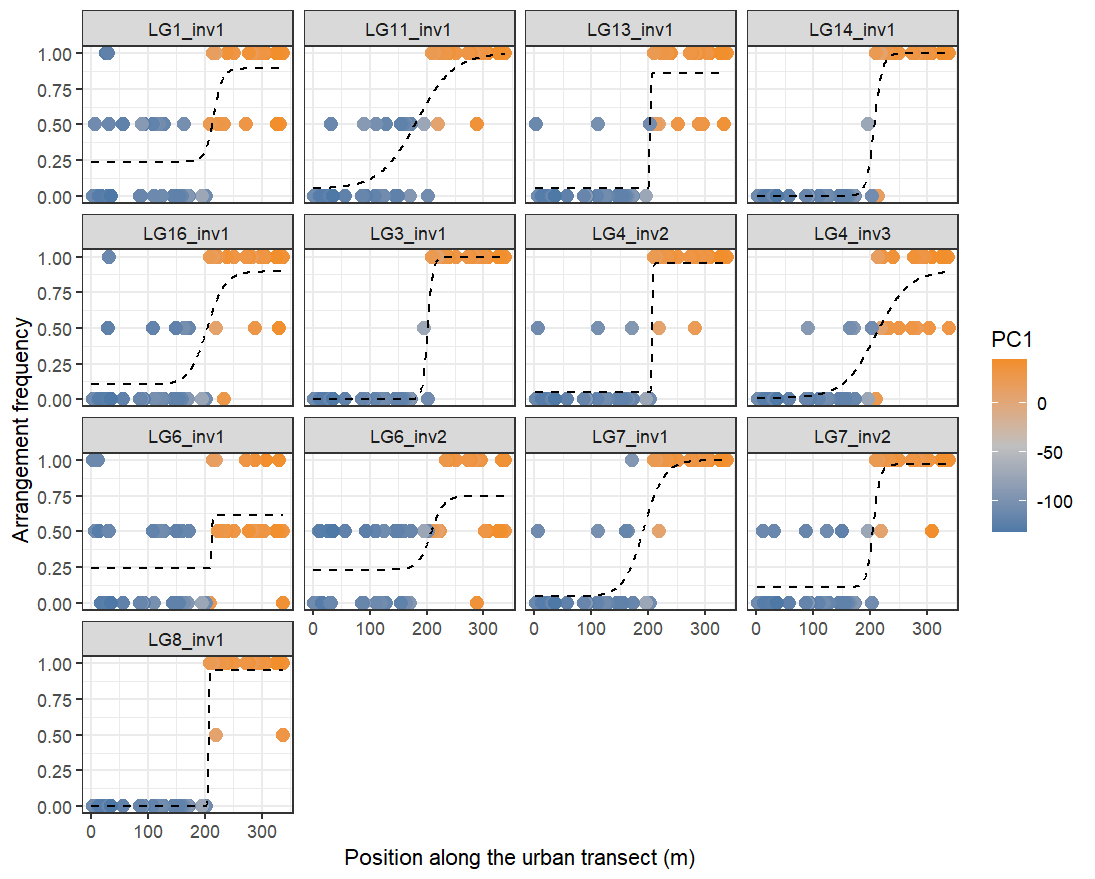

**Figure S3: Arrangement frequency cline** for the Urban transect. Dotted line represents the results of the best fitted cline with bbmle, and dots are individual snail genotypes inferred from local DAPC, and coloured by the PC1 score as in Figure 1
